# Grainy head genetically interacts with yorkie to regulate wound-induced polyploidization

**DOI:** 10.64898/2026.12.11.773265

**Authors:** Lydia M. Bischoff, Alexandra S. Nathan, Jack T. Weidenbach, Vicki P. Losick

## Abstract

Wound repair is critical for organism survival, and while many organisms replace lost cells through cell division, they can also heal wounds by cell growth. Cells can grow in size by becoming polyploid through an incomplete cell cycle (endocycle) or through the merging of two or more cells by cell fusion. In the epithelium of the adult fruit fly, both cell fusion and the endocycle occur simultaneously to repair tissue damage, including puncture wounds. Using this model of wound-induced polyploidization, the molecular mechanisms that regulate the endocycle and cell fusion can be elucidated. Grainy head (Grh), a conserved pioneer transcription factor that binds to and remodels chromatin, was previously found to regulate cell cycle, adhesion, and barrier gene expression to facilitate epithelial differentiation and wound healing. However, Grh’s role in polyploid cell growth, which occurs in the post-embryonic fly epithelium, had not been tested. Here, we find that Grh regulates wound-induced polyploidization by controlling the extent of cell fusion and the endocycle, which contribute to the rate of wound closure. The co-transcription activator yorkie (yki) is also required to regulate wound-induced polyploidization and our results show yki-dependent gene expression and polyploid cell growth are also dependent on Grh. Therefore, we propose a model in which Grh’s pioneer activity is necessary for the expression of genes that facilitate cell fusion and the endocycle during wound repair.

## Introduction

All organisms have evolved tissue repair strategies to promote healing, restore tissue integrity, and compensate for cell loss (Poss & Tanaka, 2024). Tissue repair requires either cell division or cell growth, and cells can grow in size by becoming polyploid (Bailey et al., 2021). Polyploidization occurs by whole genome duplication through the merging of two or more cells by fusion or through an incomplete cell cycle, known as the endocycle (Edgar et al., 2014; Orr-Weaver, 2015). Many organisms, from flies to humans, depend on polyploid cell growth as a sole or complementary mechanism to cell proliferation to heal following tissue damage (Cohen et al., 2018; Lazzeri et al., 2018; Lin et al., 2020; Losick et al., 2013; Tamori & Deng, 2013; Wang et al., 2018; Weng et al., 2022; Wilkinson, Alencastro, et al., 2019; Wilkinson, Delgado, et al., 2019).

The physiological roles of polyploidy in wound repair have begun to be elucidated, including maintaining organ size, healing in the presence of genotoxic stress, and compensating for lost tissue mechanics (Adhikari et al., 2026; Cohen et al., 2018; Grendler et al., 2019; Lazzeri et al., 2018; Lin et al., 2020; Losick & Duhaime, 2021; Shen et al., 2026; Tamori & Deng, 2013). Like cell proliferation, the extent of polyploid cell growth is dependent on signal transduction pathways that regulate entry into the cell cycle (i.e. G-S phase) (Cohen et al., 2018; Grendler et al., 2019). This includes the Hippo signal transduction pathway, which negatively regulates the co-transcriptional activator, yorkie (yki) (*Drosophila*) and Yap (mammals) (Oh & Irvine, 2010; Thompson & Cohen, 2006). Yki/Yap regulate the entry and extent of endoreplication in both flies and mice by transcriptionally regulating G-S phase genes that control the extent of polyploidization in development and tissue repair (Adhikari et al., 2026; De Chiara et al., 2022; Grendler et al., 2019; Losick et al., 2016; Shu & Deng, 2017). What remains more poorly understood, however, are the genes that genetically interact with *yki* to control the polyploid cell growth post injury.

Another conserved gene, *grainy head* (*grh*) or the protein, Grh, is a pioneer transcription factor that regulates epithelial development and wound healing in flies and mice (Bray & Kafatos, 1991; Mace et al., 2005; Pare et al., 2012; Sundararajan et al., 2020). Pioneer transcription factors regulate gene expression by binding to nucleosomes to remodel closed chromatin, allowing other transcription factors to bind and activate or repress gene expression (Freund et al., 2024; Zhou et al., 2025). Grh regulates epithelial differentiation and wound healing by directly or indirectly controlling expression of cell adhesion, barrier, and cell cycle genes in *Drosophila* (Hayashi et al., 1999; Kim & McGinnis, 2011; Mace et al., 2005; Narasimha et al., 2008; Pare et al., 2012). In wound healing, *grh* was found to be required for assembly of the actomyosin ring, which speeds wound closure in the fly pupa notum following a laser injury (Cristo et al., 2018). However, *grh*’s role in the generation of wound-induced polyploid cells has yet to be investigated. The post-embryonic *Drosophila* epithelium heals various types of injuries through the generation of a multinucleated, polyploid cell also known as a syncyntium (Galko & Krasnow, 2004; Losick et al., 2013; Shen et al., 2026; White et al., 2024; White et al., 2023). The multinucleated, polyploid cell in the adult fly is generated through cell fusion and the endocycle, which occur simultaneously to close the wound (Losick et al., 2013). Grh is constitutively expressed in the fly epithelial cells; therefore we hypothesized that Grh may be required to program cells to either fuse or endocycle post injury.

Here, we find that Grh regulates wound-induced polyploidization by controlling both the extent of cell fusion and the endocycle. Yki also regulates these mechanisms of polyploid cell growth and the knockdown of *grh* is sufficient to inhibit *yki*-dependent gene expression and polyploid cell growth post injury (Losick et al., 2016). Therefore, we speculate that the genetic interaction is based on Grh’s pioneer activity through chromatin remodeling that would allow yki, and potentially other transcription factors, to regulate the expression of genes that permit epithelial cells to grow in size post injury.

## Results and Discussion

### Epithelial cells require *grainy head (grh)* to endocycle and fuse post injury

To study the role of *grh*, we first devised a strategy to reliably recognize epithelial nuclei without this marker (Figure 1A). Epithelial cells in the ventral fly abdomen are sandwiched between the external cuticle and overlaying lateral muscle fibers and differ from other abdominal nuclei in shape and positioning within the abdomen (Figure S1A). The abdominal cavity is also filled with fat body cells that loosely associate with the ventral abdomen and can be gently washed off post fixation (Figure S1B and see Methods). Therefore, epithelial nuclei can be reliably quantified based on their nuclear morphology, position, and absence of other cell type specific markers (Figure S1A-1C).

**Figure 1.**
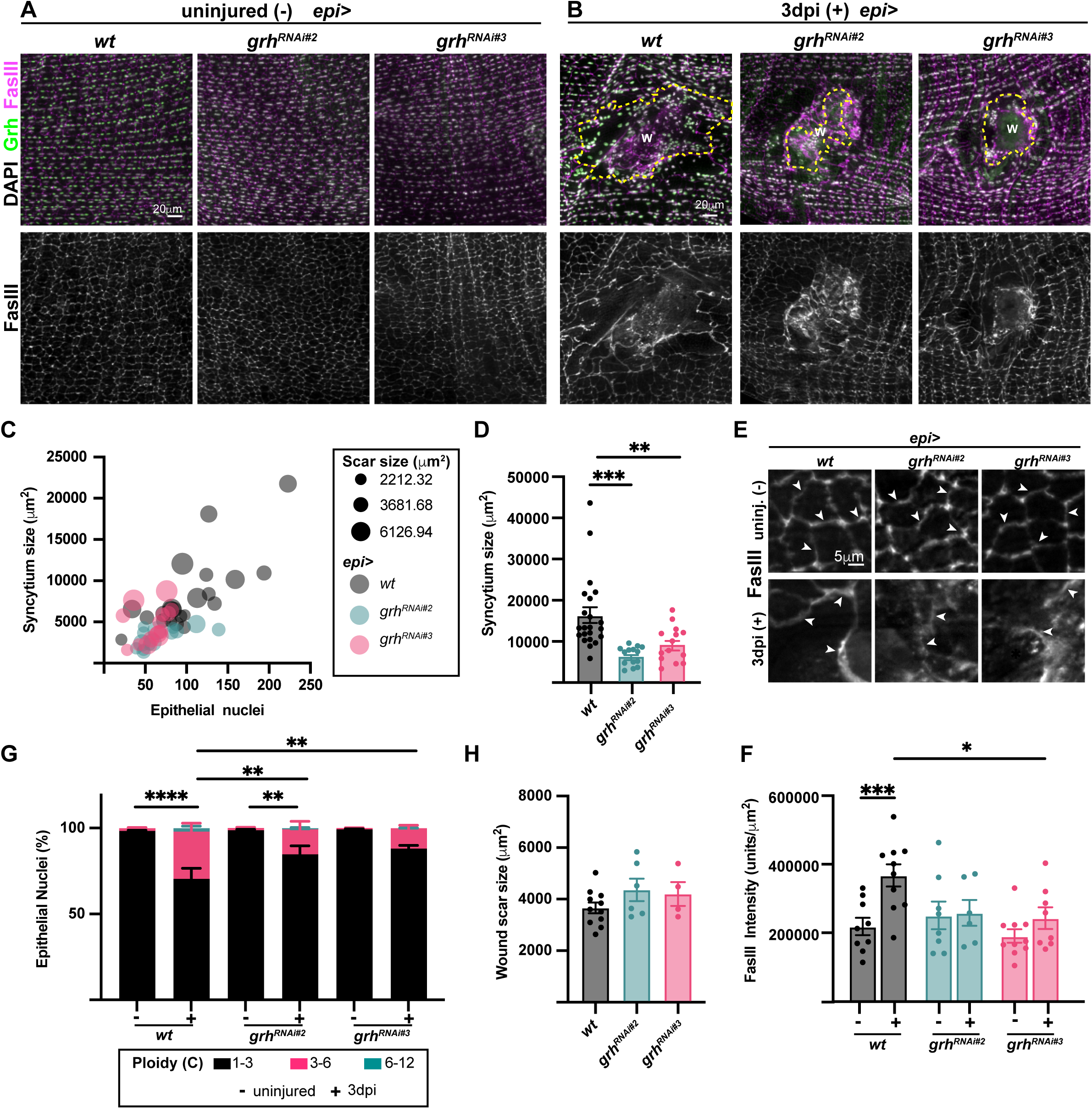
Knockdown of *grh* reduces cell fusion and endocycle post injury. (A) Representative immunofluorescent images of the uninjured adult fly epithelium or (B) at 3 days post injury (dpi). Epithelial cell nuclei (Grh, green), cell septate junctions (FasIII, magenta), all nuclei (DAPI, gray), the syncytium (dashed outline, yellow), and wound site (W). (C) Quantification of syncytium size vs number of nuclei per strains indicated as well as the (D) average syncytium size with significance determined by One-way ANOVA with Dunnett’s multiple comparison’s test with P-values, *P<0.05, **P<0.01, ***P<0.001, and ****P<0.0001. (E) Immunofluorescent images of FasIII expression along epithelial cell junctions from uninjured or 3dpi strains. Arrowheads denote representative borders measured and their (F) quantification. Significance determined by Two-way ANOVA with Tukey’s multiple comparison and P-values as noted in (D). (G) Epithelial nuclear ploidy in uninjured or 3dpi strains and (H) melanin wound scar sizes used. Data represents the mean +/-standard error with significance determined by Two-way ANOVA with Tukey’s multiple comparison and P-values as noted in (D). Significance in (H) was determined with a One-Way ANOVA with Tukey’s multiple comparison test.

An adult-enriched epithelial Gal4 driver (*epi>*) was then used to genetically control *grh* expression and determine its role in wound healing and polyploidy in the fruit fly, *Drosophila melanogaster* (Bailey et al., 2020; Losick et al., 2013; Losick et al., 2016). To do so, *grh* was specifically knocked down using RNAi or knocked out using UAS-u^XS^Cas9 and guideRNA strains (Mohr et al., 2014; Port et al., 2020; Zirin et al., 2022). Both genetic strategies effectively reduced Grh expression in the epithelial nuclei without altering epithelial cell organization nor number of nuclei within the adult ventral epithelium (Figure 1A, S1C, S1E, S1F, and S2A). Next, *grh’s* effect on wound-induced polyploidy was determined by injuring adult female flies with a minute insect pin (Losick et al., 2013). In the *wild-type* (*wt*) strain, we observed a central enlarged syncytium 3 days post injury (3dpi), as expected, which encompassed the area under the wound site (W) (Figure 1B and 1C). When *grh* was either knocked down (*grh^RNAi^*) using two non-overlapping RNAis or knocked out (*u^XS^Cas9*, *grh^gRNA^*), we saw a reduction in the number of nuclei per syncytium and in turn, a reduced syncytium size regardless of the wound size (Figure 1B-1D, S1H, S2B, and S2C). The syncytium cell border also appeared to be less defined in the *grh* mutants, so we measured the intensity of septate junction protein, FasIII, along the epithelial cell junctions both pre- and post-injury. FasIII expression was significantly upregulated 1.7-fold along the syncytium cell borders in the *wt* strain post injury (Figure 1B, 1E, and 1F). This enhanced FasIII expression was lost in the *grh* knockdown strains and FasIII intensity was not significantly different from uninjured cell borders. Therefore, upregulation of FasIII and generation of the enlarged syncytium at the site of injury is dependent on *grh*.

Grh has been reported to regulate expression of the adhesions, including β-integrin (*myospheroid* (*mys*)) in *Drosophila*, which we previously found regulated syncytium size (Besen-McNally et al., 2021; Narasimha et al., 2008). Therefore, we investigated if *grh* regulates mys expression. We observed an increase in mys expression at 3dpi, as expected, within epithelial area surrounding the wound site, but knockout of *grh* did not reduce mys expression (Figure S2F and S2G). Genomic studies have identified hundreds of Grh direct or indirect target genes (Jacobs et al., 2018; Nevil et al., 2017; Pare et al., 2012). One intriguing study identified cell wall, cuticle, and proteolytic genes that were differentially expressed in fungus, *Neurospora,* as well as *Drosophila* embryo that were dependent on *grh* (Pare et al., 2012). Interestingly, the *Neurospora grh* mutants had a conidial-separation phenotype, meaning that the *grh* fungal mutants failed to disperse spores. Fusing cells also need to separate or breakdown cell junctions and therefore one possibility is that the proteolytic and/or cell wall synthesis genes regulated by Grh are necessary for syncytium generation. Hence, future studies are warranted to identify the Grh-chromatin binding sites in the adult fly epithelium and transcriptional gene expression changes that facilitate cell fusion post injury.

Grh has also been reported to transcriptionally control expression of the DNA replication gene, PCNA, so next we investigated if *grh* regulates the endocycle post injury as well (Hayashi et al., 1999). Epithelial nuclear ploidy was determined by measuring relative DNA content based on DAPI intensity (Bailey et al., 2020; Losick et al., 2016). As expected, an average of 33.4% of the epithelial nuclei surrounding *wt* fly wounds were polyploid with a nuclear DNA content ≥3C at 3dpi (Figure 1G and S2D). The genetic loss of *grh*, by knockdown (*grh^RNAi^*) or knockout (*grh^gRNA^)*, significantly reduced nuclear ploidy by 2-fold or more (Figure 1G and S2D). The extent of endoreplication is dependent on wound size, therefore we ensured all samples analyzed were consistent as well as greater than 3,000μm^2^ (Figure 1H, S1H, and S2E) (Jalkut et al., 2026). As result, we have found that *grh* appears to be a regulator of wound-induced polyploidization as it is required for optimal cell fusion as well as the endocycle post injury.

### The epithelial knockout of *grh* delays wound closure

Both cell fusion and the endocycle are necessary for epithelial cells to grow and close the wound, hence we tested if genetic loss of *grh* would affect wound healing (Losick et al., 2013). Wound closure was measured using the epithelial expression of membrane bound RFP (*epi>CD8.mRFP*) strain (Bailey et al., 2020; Besen-McNally et al., 2021). As expected at 3dpi, the *wt* flies efficiently closed its wounds with minimal open area (an average open area of ∼6% relative to the wound size, see Methods) (Figure 2A and 2B). In comparison, ∼80% of wound area was open when polyploidization was inhibited through the simultaneous block of cell fusion (*Rac^DN^)* and the endocycle (*E2F1^RNAi^*). However, the epithelial wounds in the *grh* knockdown strains still closed by 3dpi, with average open area comparable to their respective *wt* strains. We attribute this difference, between the polyploidy inhibited strains, to our observation that *grh^RNAi^* reduces, but does not completely inhibit, cell fusion nor the endocycle (Figure 1). Therefore, we next tested if the epithelial specific knockout of *grh*, which more strongly inhibited the endocycle, would result in a wound closure defect (Figure S2D). Indeed, we observed a slight, but significant increase in the open epithelial area under the melanin scar at 2dpi (Figure 2C and 2D). By 3dpi, however, the epithelial wounds with *grh* knocked out appeared to have closed, comparable to the *wt* strain. A syncytium still forms, albeit reduced in size, in the *grh^gRNA^* knockout strain likely enabling the epithelial wounds to close by this later timepoint. Therefore, *grh* appears to be required for optimal wound closure due to the significant reduction in both cell fusion and the endocycle post injury.

**Figure 2.**
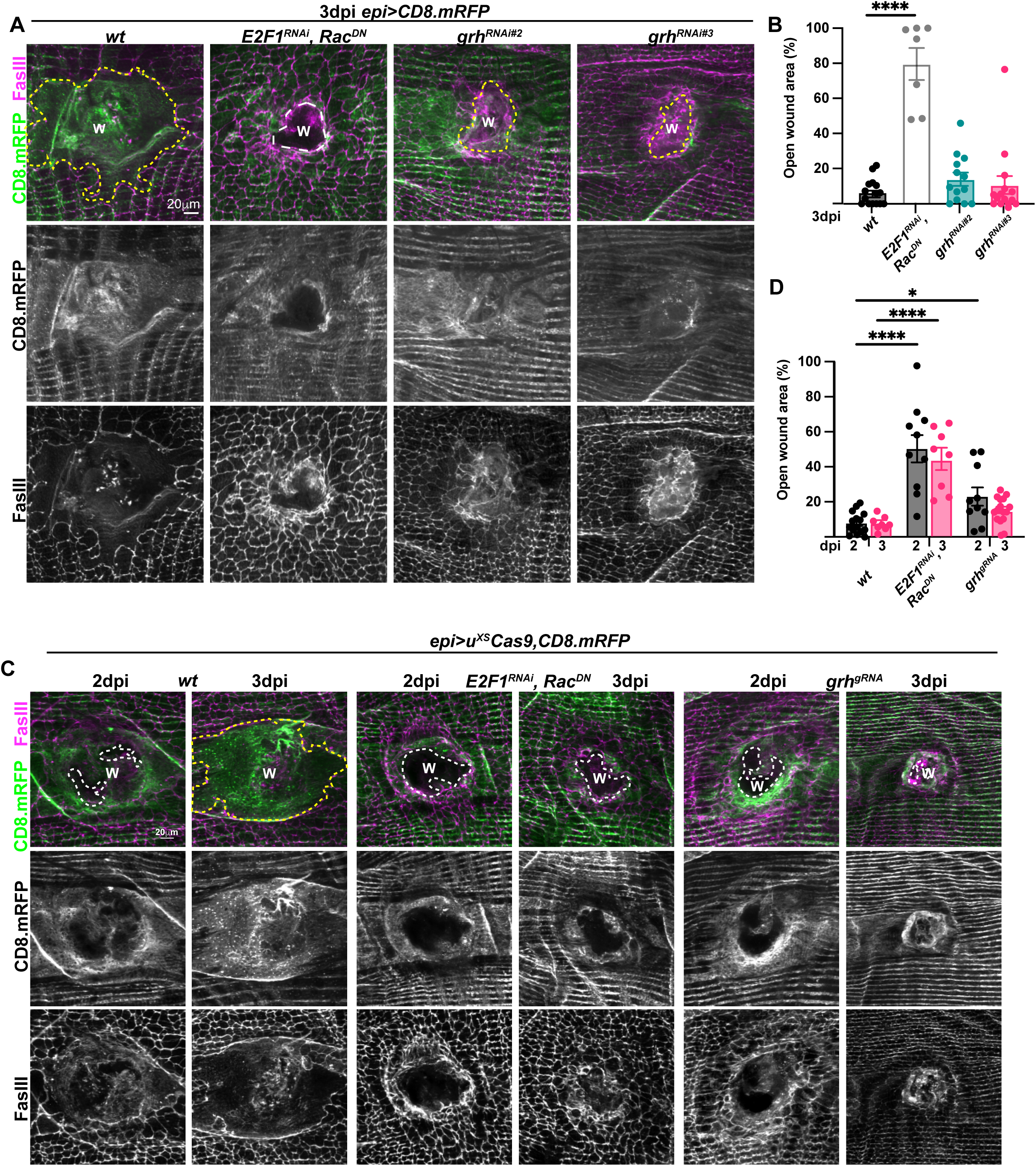
Epithelial wound healing is delayed when *grh* is knockout. (A) Representative immunofluorescent images of adult fly epithelium at 3dpi or (C) at 2 and 3dpi in strains expressing membrane bound RFP (CD8.mRFP, green) as indicated. Cell septate junctions (FasIII, magenta), the syncytium (yellow dashed outline), open area (white dashed outline), and wound site (W). (B and D) Quantification of open wound area, which is determined as the percent epithelial area under the melanin (wound) scar that remains open at times indicated. Data represents the mean +/-standard error with significance determined by One-way ANOVA with Dunnett’s multiple comparisons test (B) or Two-way ANOVA with Tukey’s multiple comparisons test (D) with P-values, *P<0.05 and ****P<0.0001.

### Overexpression of *grh* is sufficient to modestly affect wound-induced polyploidization

To test whether *grh* expression itself is sufficient to induce polyploidization, we overexpressed *grh* in the fly epithelium (*epi>grh^OE^*), which led to the significant upregulation of Grh by 3-fold (Figure S1D and S1E). However, doing so resulted in alterations to the epithelial organization (enlarged and irregular cell sizes) due to a reduction in the number of nuclei per unit area as well as a corresponding increase in nuclear ploidy (Figure S1F and S1G). Therefore, we conditionally regulated *grh’s* expression using the Gal80 auxin inducible degron (Gal80^AiD^) in combination with the epi-Gal4/UAS system (McClure et al., 2022). The conditional expression of *grh* was first validated by rearing *wt* and *grh^OE^* fly strains in food with 5mM auxin (“grh on”) or without 0mM auxin (“grh off”) for 2 days (d) and 5d, which represents the duration needed for the pre- or post-injury assays (Figure S3A). Indeed, we found that flies fed auxin (5mM) upregulated *grh* ∼2-4 fold, whereas flies fed control food (0mM) did not (Figure S3B and S3D). Although we saw a slight increase in epithelial nuclei in *wt* flies fed 5mM auxin, overall, the epithelial organization, number of nuclei, and ploidy (2C) remained unchanged when *grh* expression was conditionally regulated using this genetic system (Figure S3B-S3E).

Next, we investigated how the conditional regulation of *grh* affected wound-induced polyploidization. First, we verified that *grh* overexpression was retained post injury (Figure 3A-3C). Grh expression is significantly increased in epithelial nuclei surrounding the wound post injury, but its conditional overexpression maintains enhanced expression both pre- and post-injury (Figure 3B). At 3dpi, we observed a significant reduction in the size of the syncytium generated when *grh* was conditionally overexpressed (Figure 3C-3E). The reduction in syncytium size was comparable to the genetic loss of *grh*, suggesting that a *wt* level of Grh expression is necessary to regulate the extent of cell fusion post injury (Figure 3E vs 1D). The epithelial nuclear ploidy on the other hand had the opposite effect, wherein *grh* overexpression caused a slight increase in the percent of polyploid nuclei, particularly in ≥6.0C category (Figure 3F and 3G). There was no significant change in the wound size that could explain the enhanced nuclear ploidy observed (Figure 3H). Therefore, *grh* is required and sufficient to activate the endocycle, albeit to a modest extent. Tight control of *grh* expression appears to be necessary to promote and not inhibit syncytium formation post injury.

**Figure 3.**
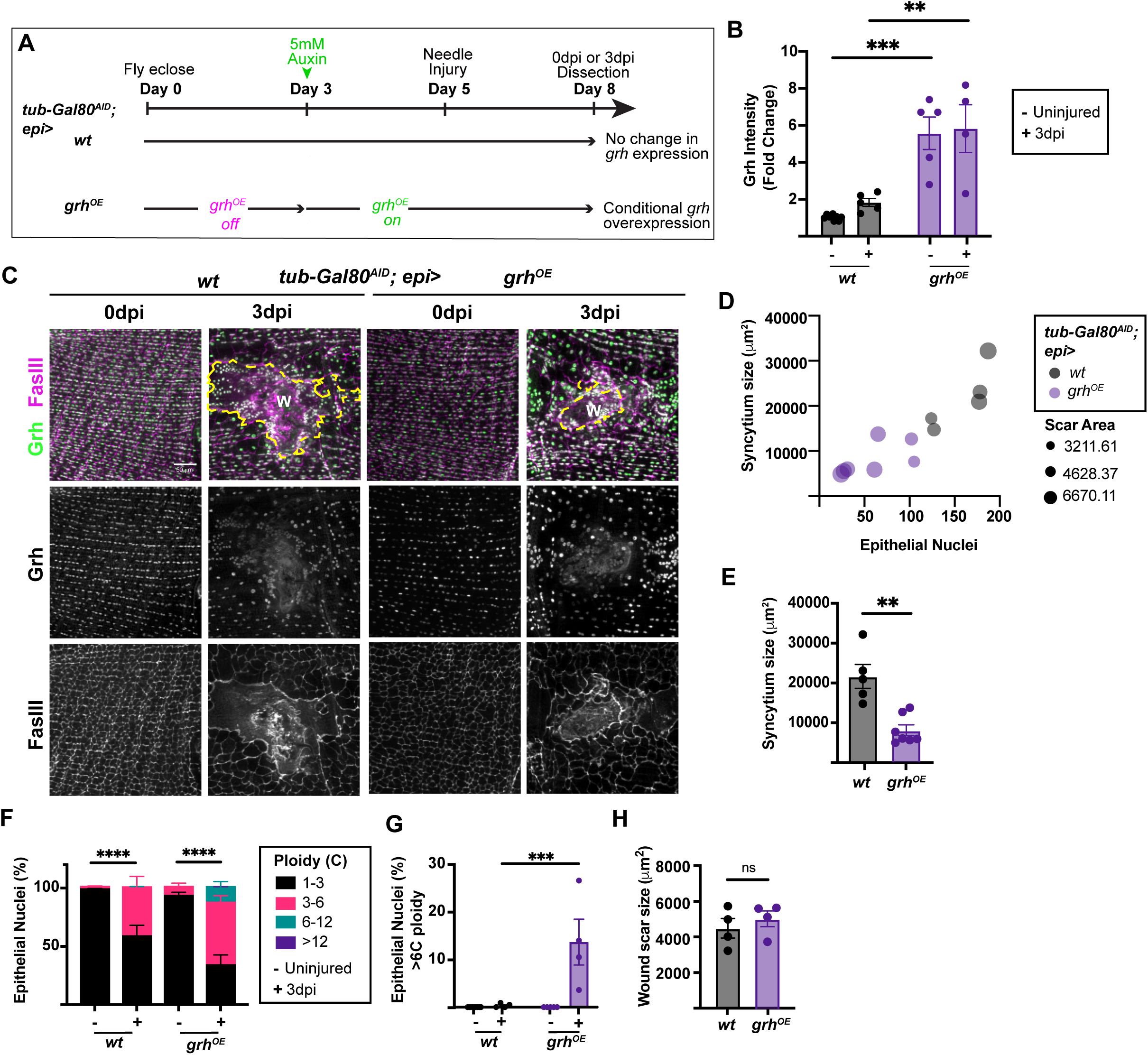
Conditional overexpression of *grh* alters wound-induced polyploidy. (A) Illustration of the conditional overexpression of *grh* using auxin food supplement to degrade the Gal80^AID^ and permit *epi-Gal4* expression of *grh*. (B) Quantification of Grh expression in uninjured (-) and 3dpi (+) flies reared in the absence (0mM) or presence of auxin (5mM) as indicated in (A). Data represents mean +/-standard error with significance determined by Two-way ANOVA with Tukey’s multiple comparisons test with P-values, **P<0.01, ***P<0.001, and ****P<0.0001. (C) Representative immunofluorescent images of adult fly epithelium at 3dpi in strains indicated. Epithelial cell nuclei (Grh, green), cell septate junctions (FasIII, magenta), all nuclei (DAPI, grey), the syncytium (dashed outline, yellow), and wound site (W). (D and E) Quantification of mean syncytium size +/-standard error at 3dpi in indicated fly strains with significance determined by the unpaired T-test. (F-H) Epithelial nuclear ploidy and related wound scar sizes used and data analyses are as described for (B) and (E).

### Wound-induced polyploidization is dependent on the genetic interaction of *grh* and *yki*

Grh has been identified as a pioneer transcription factor, which is a class of transcription factors that regulate gene expression by binding to nucleosomes to remodel chromatin and allowing, potentially, other transcription factors to bind (Freund et al., 2024; Sundararajan et al., 2020). Yorkie (yki) is another transcription factor, specifically a co-transcriptional activator, that we previously found regulates wound-induced polyploidization similar to *grh* (Losick et al., 2013; Losick et al., 2016; Oh & Irvine, 2010). Therefore, we hypothesized that the *grh*-dependent reduction in the endocycle and/or cell fusion could, in part, be due to the inability of yki to activate the gene expression program necessary for polyploid cell growth.

Therefore, we first tested if yki-dependent gene expression was affected by the knockdown of *grh*. The microRNA *bantam*, is a known yki-dependent transcriptional target, which we previously showed is dependent on yki post injury (Grendler et al., 2019; Thompson & Cohen, 2006). As expected, we observed robust induction of *bantam* reporter (*ban-lacZ*) at 2dpi (Figure S4A-S4D). Overexpression of *yki* (*yki^OE^*) further upregulated *ban-lacZ* expression, whereas *grh^RNAi^* silenced it post injury (Figure S4B and S4C). Next, we tested and remarkably found that the knockdown of *grh* was sufficient to inhibit *ban-lacZ* expression even when *yki* was overexpressed. We did observe a slight increase in *ban-lacZ* expression in uninjured epithelium, but we confirmed that co-expression of *grh^RNAi^ and yki^OE^* effectively reduced Grh while still permitting yki to be overexpressed by immunostaining for each protein separately (Figure S4E and S4F). Therefore, yki-dependent gene expression appears to be dependent on *grh* post injury.

Our prior studies also showed that yki regulates the endocycle via expression of *CycE*, *E2F1*, and *Myc* (Grendler et al., 2019). If yki-dependent gene expression is inhibited by genetic loss of *grh*, then we would expect that the endocycle would also be blocked even when *yki* is overexpressed. To test this sceranio, we measured epithelial nuclear ploidy for uninjured and 3dpi strains (Figure 4A and 4B). As expected, epithelial nuclear ploidy remained diploid in all the uninjured strains. At 3dpi, nuclear ploidy was significantly enhanced in both *wt* and even more so in the *yki^OE^* strains with similar wound sizes as expected (Figure 4A-4C). However, in a fly strain that simultaneously knocked down *grh* and overexpressed *yki* (*grh^RNAi^; yki^OE^*) in the epithelium, a significant reduction in polyploid epithelial nuclei was observed, remarkably to the same level as *grh^RNAi^* alone at 3dpi. In addition to the endocycle, our prior studies reported that *yki* regulates the syncytium size and here we find that *yki^OE^* strain also results in enhanced syncytium size post injury (Figure 4A, 4D, and 4E) (Losick et al., 2013). Therefore, the genetic interaction between *yki* and *grh* appears to affect cell fusion as the size of syncytium is significantly reduced to a similar extent as knockdown of *grh*.

**Figure 4.**
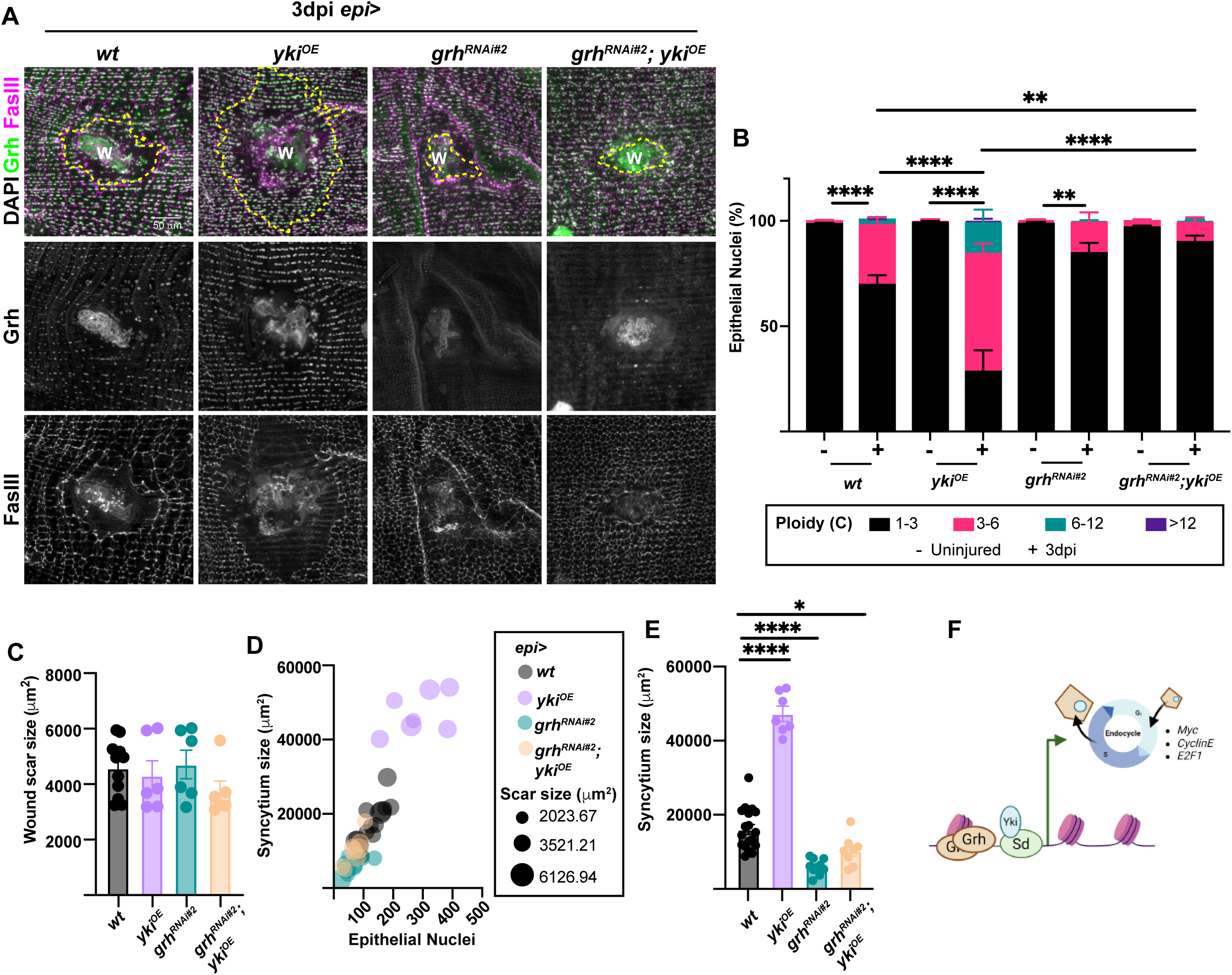
Grh and yki genetically interact to regulate wound-induced polyploidy. (A) Representative immunofluorescent images of adult fly epithelium at 3dpi in strains indicated. Epithelial cell nuclei (Grh, green), cell septate junctions (FasIII, magenta), all nuclei (DAPI, gray), the syncytium (dashed outline, yellow), and wound site (W). (B) Quantification of epithelial nuclear ploidy at 3dpi and data represents the mean +/-standard error with significance determined by Two-way ANOVA with Tukey’s multiple comparisons test and P-values, *P<0.05, **P<0.01, ***P<0.001, and ****P<0.0001. (C) Quantification of wound scar sizes. Scar size significance was determined by One-way ANOVA with Tukey’s multiple comparisons test and P-values as noted in (B). (D) The number of nuclei per syncytium size as well as (E) the syncytium size in strains indicated. Data represents the mean +/-standard error with significance determined by One-way ANOVA with Dunnett’s multiple comparisons test and P-values as noted in (B). (F) Illustration of genetic interaction of Grh and yki via Grh’s pioneer activity, which could facilitate yki-dependent gene expression through its DNA-binding partner scalloped (sd). Created with Biorender.com.

Based on these finding, we hypothesize that the genetic interaction between *yki* and *grh* is at the level of chromatin accessibility. This hypothesis fits with our findings that both yki-dependent *bantam* expression and the endocycle are epistatic to *grh*. Knockdown of *grh* is sufficient to reduce both *ban-lacZ* reporter expression and endocycle post injury even when *yki* is overexpressed. If Grh is absent, then chromatin would remain closed, and yki would be unable to induce gene expression presumably through its DNA-binding partner scalloped (sd) (Wu et al., 2008; Zhang et al., 2008) (Figure 4F). Alternatively, yki may directly interact with Grh to transcribed the genes that facilitate polyploidization, as PCNA has a Grh consensus bindng site in its regulatory region (Hayashi et al., 1999). Therefore, an important next step will be to determine whether yki and Grh directly or indirectly interact and the gene expression program necessary for polyploid cell growth post injury.

Finally, the genetic interaction between *grh* and *yki* has further implications for human health and disease (Gjelsvik et al. 2019). Polyploid cells are critical for normal development and organogenesis as many somatic cell types become undergoe whole genome duplication as part of their normal differentiation program (Edgar et al., 2014; Orr-Weaver, 2015). However, under conditions of stress, polyploidy can arise and be both beneficial (i.e. wound healing) and detrimental when unregulated (i.e. cancer or disease) (Adhikari et al., 2026; Bailey et al., 2021; Cohen et al., 2018; De Chiara et al., 2022; Grendler et al., 2019; Lin et al., 2020; Losick & Duhaime, 2021). Sixty percent of solid tumors are composed of polyploid cells, where polyploidy has been found to be a driver of aneuploidy (Almeida Machado Costa et al., 2022; Herriage et al., 2024). While the initiating signal of polyploidy remains unclear, mutations in human *Grainyhead-like* (*GRHL*) genes are causative of numerous cancers including skin, breast, lung, kidney, and liver (Gasperoni et al., 2022; Sundararajan et al., 2020). Interestingly, cells in these organs have also been reported to become polyploid in development and/or in response to stress. Based on our findings, we hypothesize that the mammalian *GRHL* genes have a conserved role in regulating polyploidy via endoreplication and/or cell fusion, which are necessary to promote development and limit disease in these organs as well.

## Materials and Methods

### *Drosophila* husbandry, strains, reagents, and immunostaining conditions

*Drosophila melanogaster* strains reared in vials on standard cornmeal agar yeast food (Archon Scientific) at 25°C in 60% humidity with 12h light, dark cycle. The strains used in this study were acquired from stock centers or research laboratories as indicated in Table S1. Female fruit flies were dissected, wounded, and immunostained as previously reported (Bailey et al., 2020). Fat body was blown off the fixed tissue using a plastic pipette filled with 1xPBS. The pipette was held at about a 45 degree angle with repeated pipetting to clear the associated fat body cells. Antibodies used in this study are listed in Table S2. In addition, the abdominal tissue was also co-stained with Alexa fluoro 633-Phalloidin (Fisher Scientific cat#A22284, 1:200) to detect lateral muscle fibers. For Gal80^AID^ strains, 5mM of auxin (Phytotech Labs #N610) was mixed into fly food when it was warm to the touch and allowed to cool overnight before use. Fly food was stored at 4^0^C for up to 2 weeks.

### Wound closure assay

Flies expressing a membrane-bound UAS-mCD8RFP under epi-Gal4 control were injured, dissected at the indicated time points, fixed, and stained with antibodies to RFP and FasIII (Table S2). All samples were imaged under the same conditions and settings and the percentage open wound area was determined by measuring the open wound area versus the melanin wound scar area as previously reported (Bailey et al., 2020).

### Image analysis for syncytium, ploidy, and intensity measurements

All images were acquired with the Zeiss Axio Imager Z2 with ApoTome using a 20x or a 40x dry objective. Full Z-stack images were taken at 0.5μm per slice and flattened into a SUM of stacks projections using FIJI/ImageJ (SCR_002285) imaging software for all analyses. The syncytium size (area, μm^2^) was determined by outlining the central cell border based on the FasIII immunostain. The epithelial nuclei within the syncytium were determined based on their DAPI nuclear morphology, position/depth within the abdomen, as well as a lack of the muscle enriched actin phalloidin stain. FasIII intensity was determined by outlining 50 cell borders in uninjured samples and at least 75% of the syncytium cell border in injured tissues. Epithelial nuclear ploidy was determined by outlining all nuclei within the 250μm x 250μm area surrounding the wound site as previously described (Bailey et al., 2020). The epithelial nuclear ploidy (C) was calculated based on DAPI intensity (raw integrated density – background) of each nucleus versus the average nuclear ploidy of the uninjured *wt* strain and multiplied by two. The nuclear ploidy graphed is based on the following ranges: 1C-3C [0.6-2.99], 3C-6C [3.0-5.99], 6C-12C [6.0-12.99], ≥12C [≥13.0].

### Replicates and Statistical Analysis

All experiments were performed in triplicate with at least three biological replicates (fruit flies) resulting in a total n of 10 flies analyzed unless otherwise noted. Raw values from each graph are available in the Source data file. Excel was used for basic calculations (ex. ploidy, syncytium size) and statistical analysis was performed using GraphPad Prism 10.1 (i.e., ANOVA with Tukey’s multiple comparisons test or Dunnett’s multiple comparisons test and Unpaired t-test) as indicated in the Figure Legend.

## Data Availability Statement

The authors affirm that all data necessary for verifying the conclusions are present within the article, figures, and Supplemental information. All raw data points reported in figures can be found in the Source data file. Additionally, the *Drosophila* strains and antibodies used in this study are listed Table S1 and S2 and are available upon request or as referenced.

## Acknowledgments

We would like to thank the members of the Losick lab, including Stefania Bonanni and Ethan Ni for critical review of this manuscript. We also thank Erin Bailey who initiated this project as a postdoc and first observed that *grh* is required for optimal endocycling as well as Thanh Truc Quynh Nguyen who assisted with the integrin expression analysis during a graduate rotation in the Losick lab. The fly strains used in this study were purchased from (with support by): the Bloomington Drosophila Stock Center (NIH P40OD018537) and Vienna Drosophila Resource Center. The FasIII antibody used in this study was purchased from the Developmental Studies Hybridoma Bank (created by the NICHD and maintained at The University of Iowa, Department of Biology, Iowa City, IA 52242, USA).

## Study Funding

This work was supported by Boston College and the National Institute of General Medical Sciences of the National Institutes of Health under Award Number R35GM124691 to V.P.L. The content is solely the responsibility of the authors and does not necessarily represent the official views of the NIH.

## Competing Interests

The authors declare no competing or financial interests.

## Authors contributions

Conceptualization: L.M.B, A.S.N., J.T.W., and V.P.L.; Methodology: L.M.B, A.S.N., J. T.W., and V.P.L; Validation: L.M.B, A.S.N., and J. T.W.; Formal analysis: L.M.B, A.S.N., J. T.W., and V.P.L; Investigation: L.M.B, A.S.N., J. T.W., and V.P.L; Resources: V.P.L. Writing - original draft: L.M.B, A.S.N., and V.P.L; Writing - review & editing: L.M.B, A.S.N., J. T.W., and V.P.L; Visualization: L.M.B, A.S.N., J. T.W., and V.P.L; Supervision: V.P.L.; Project administration: V.P.L.; Funding acquisition: V.P.L.

## Notes

### Competing Interest Statement

The authors have declared no competing interest.

