## Supplemental Information for "Grainy head genetically interacts with yorkie to regulate wound-induced polyploidization"

*Email: vicki.losick@bc.edu


This PDF file includes:
Supplemental Methods
Figures S1, S2, S3, and S4
Tables S1 and S2

### Supplemental Methods

#### Image analysis and intensity measurements

Brightfield images of the melanized wound scar were taken Olympus SZX7 microscope at 5.6x zoom using the DP22 camera and CellSens imaging software. All immunofluorescent images were acquired with the Zeiss Axio Imager Z2 with ApoTome using a 20x or a 40x dry objective. Full Z-stack images were taken at 0.5μm per slice and flattened into a SUM of stacks projections using FIJI/ImageJ (SCR_002285) imaging software for all analyses. For Grh expression analysis, epithelial nuclei within 100μm x 100μm area were circled and the background subtracted from the raw integrated density of each nucleus. This normalized measurement was then divided by the nuclear area to determine the average Grh intensity per nucleus and per fly. Mys expression within the adult fly epithelium was similarily determined expected the normalizaed integrated density was acquired from five boxes drawn between phalloidin positive lateral muscle fibers in the uninjured fly epitheliium and three boxes close to the wound site at 3dpi. The average mys intensity per unit area was determined for each fly analyzed.

The bantam reporter, *ban-lacZ*, is expressed in the epithelial nuclei and therefore epithelial nuclei were identified based on position and morphology in the fly ventral abdomen. For the uninjured strains, the normalized intensity (raw integrated density -- total background) of fifty nuclei was measured and the average βgal expression per nucleus was determined. For the 2dpi strains, seventy-five nuclei were measured within a 200μm radius of the wound site, where epithelial nuclei were reported to endocycle (Losick et al. 2016). The corresponding nuclear regions of interests were used to calculate both βgal and Grh nuclear expression in Figure S4C. Lastly, yki raw integrated density was measured for five, 50μm x 50μm, epithelial areas immunostained for yki. The background was subtracted from the yki raw integrated density and this normalized intensity was calculated as the average yki intensity per unit area per fly.

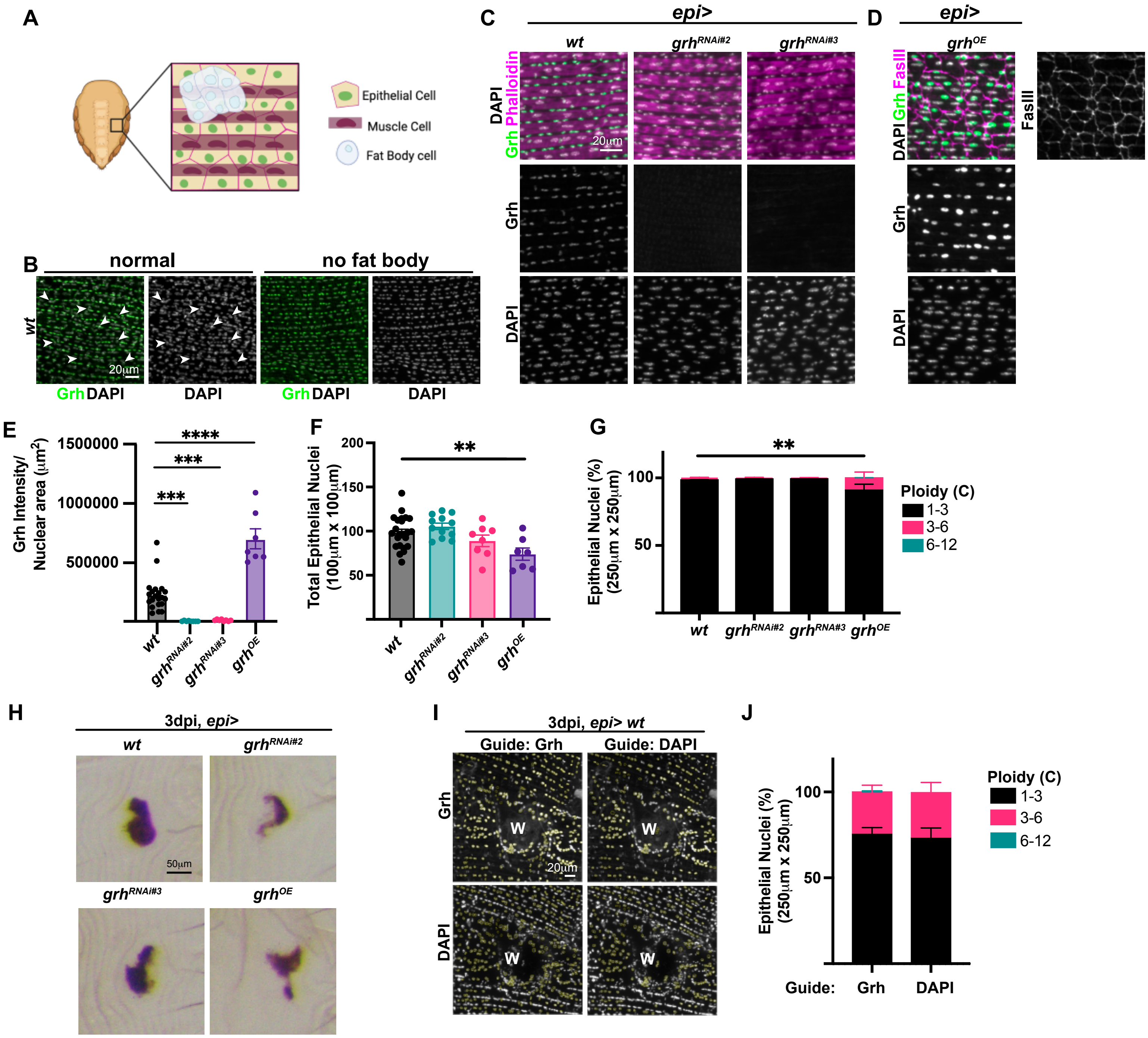


**Figure S1. Identifying epithelial nuclei and validation of *grh* regulation using the Gal4/UAS system.** (A) Illustration of cellular organization in adult female fly ventral abdomen on inside/below the cuticle and created with Biorender.com. (B) Fat body cells are washed off to more easily visualize epithelial nuclei post fixation. (C and D) Representative immunofluorescent images of the uninjured epithelium for indicated strains. DAPI-stained epithelial nuclei can be distinguished from muscle nuclei based on their circular morphology, position/depth in abdomen, and lack of actin-enriched phalloidin stain. The quantification of the (E) Grh nuclear expression, (F) number of epithelial nuclei, and (G) epithelial nuclear ploidy for indicated strains. Data represents the mean +/- standard error with statistical significance determined by One-way ANOVA with Dunnett’s multiple comparisons test and P-values, **$P<0.01$, ***$P<0.001$, and ****$P<0.0001$. (H) Brightfield images of melanin wound scar which is not affected by genetic loss of *grh*. (I) Immunofluorescent images of epithelial nuclei identified by Grh or DAPI stains. ROI (yellow outline) and wound site (w). (J) Quantification of nuclear ploidy using either Grh or solely DAPI as a guide to identify epithelial nuclei. Data represents the mean +/- standard error with statistical significance based on unpaired T-test and $P>0.05$.

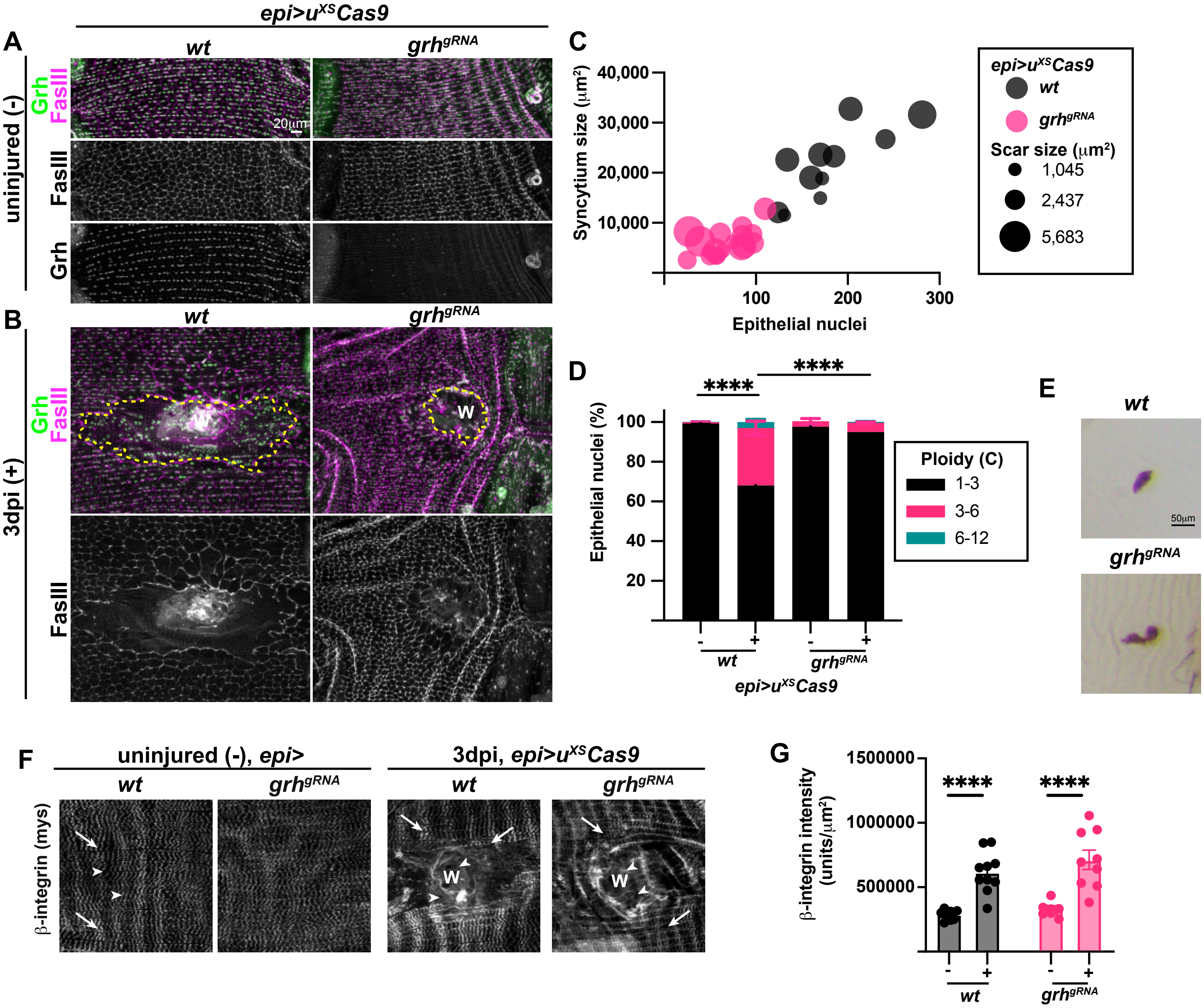


**Figure S2. Epithelial specific knockout of *grh* reduces wound-induced polyploidization, but does not affect integrin expression.** (A and B) Representative immunofluorescent images of the uninjured (-) adult fly epithelium or (B) at 3dpi (+). Epithelial cell nuclei (Grh, green), cell septate junctions (FasIII, magenta), all nuclei (DAPI, gray), the syncytium (dashed outline, yellow), and wound site (W). (C) Quantification of the syncytium size, number of epithelial nuclei, and wound scar size in indicated strains at 3dpi. (D) Quantification of epithelial nuclear ploidy uninjured (-) and 3dpi strains (+). Data represents the mean +/- standard error with statistical significance determined by Two-way ANOVA with Tukey’s multiple comparisons test and P-value, ****$P<0.0001$. (E) Brightfield images of melanin scar at 3dpi. (F) Representative immunofluorescent images of integrin (mys) expression in ventral abdomen. Mys is expressed in both lateral muscle cells (arrows) and epithelium (arrowheads). (G) Quantification of integrin expression in epithelium in uninjured (-) and 3dpi (+). Data represents the mean +/- standard error with statistical significance as noted in D.

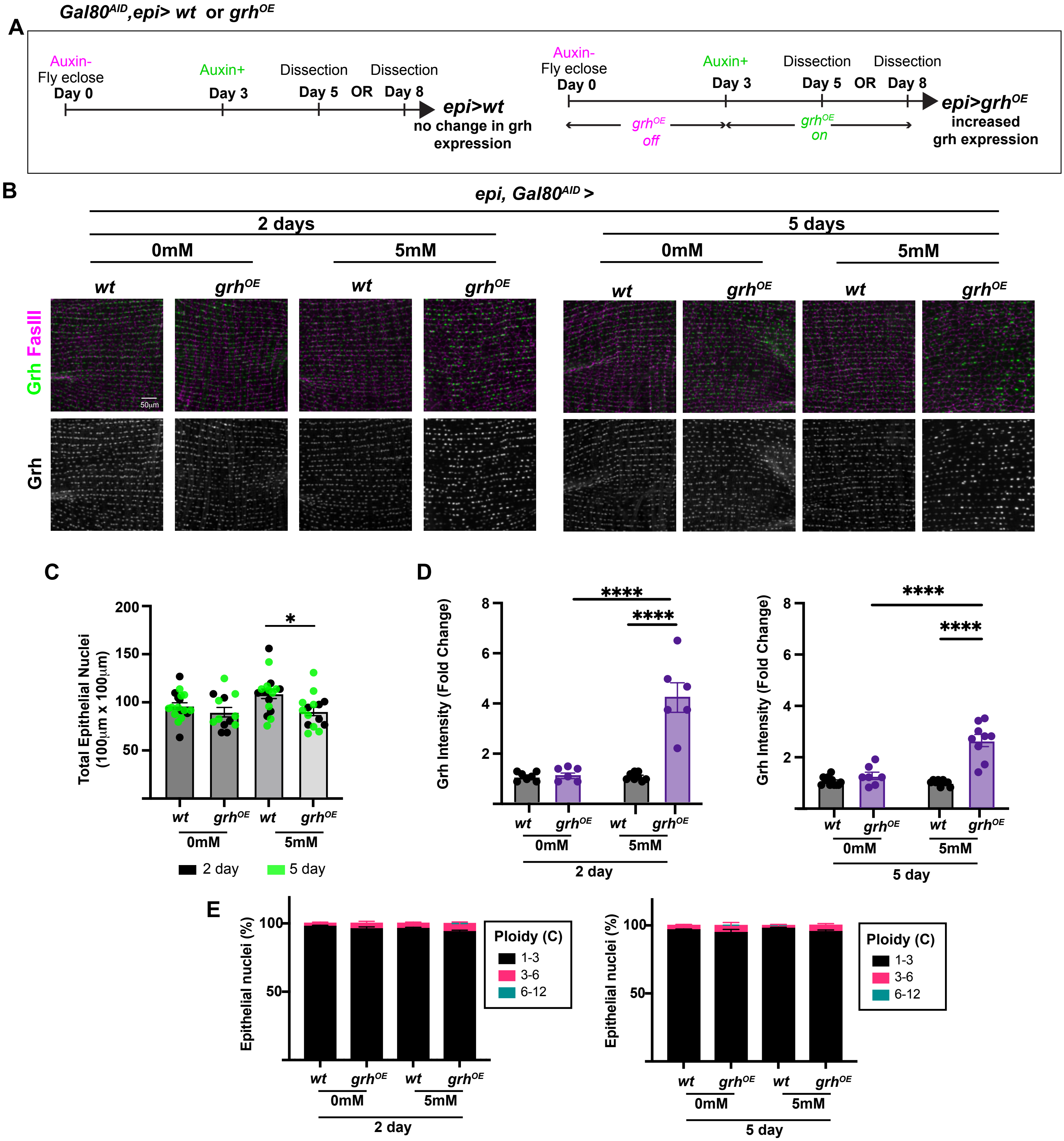


**Figure S3. Conditional overexpression of *grh* does not affect epithelial development nor ploidy.** (A) Illustration of the conditional overexpression of *grh* ($grh^{OE}$) using Gal80 auxin-inducible degron (AID) regulation of epithelial specific driver (*epi>*). Strains were reared without auxin (0mM) or with auxin (5mM) enabling the conditional overexpression of *grh*. (B) Representative immunofluorescent images of epithelium in the strains indicated after 2d or 5d on auxin supplemented food. Epithelial cell junctions (FasIII, magenta) and nuclei (Grh, green). (C) Quantification of fold change in Grh expression in strains indicated -/+ auxin food. (D) Epithelial nuclei number does not change when *grh* expression is conditionally regulated. (E) Quantification of epithelial nuclear ploidy in strains indicated -/+ auxin food. Data represents the mean +/- standard error with significance determined by Two-way ANOVA with Tukey’s multiple comparisons test and P-values, *P<0.05 and ****P<0.0001

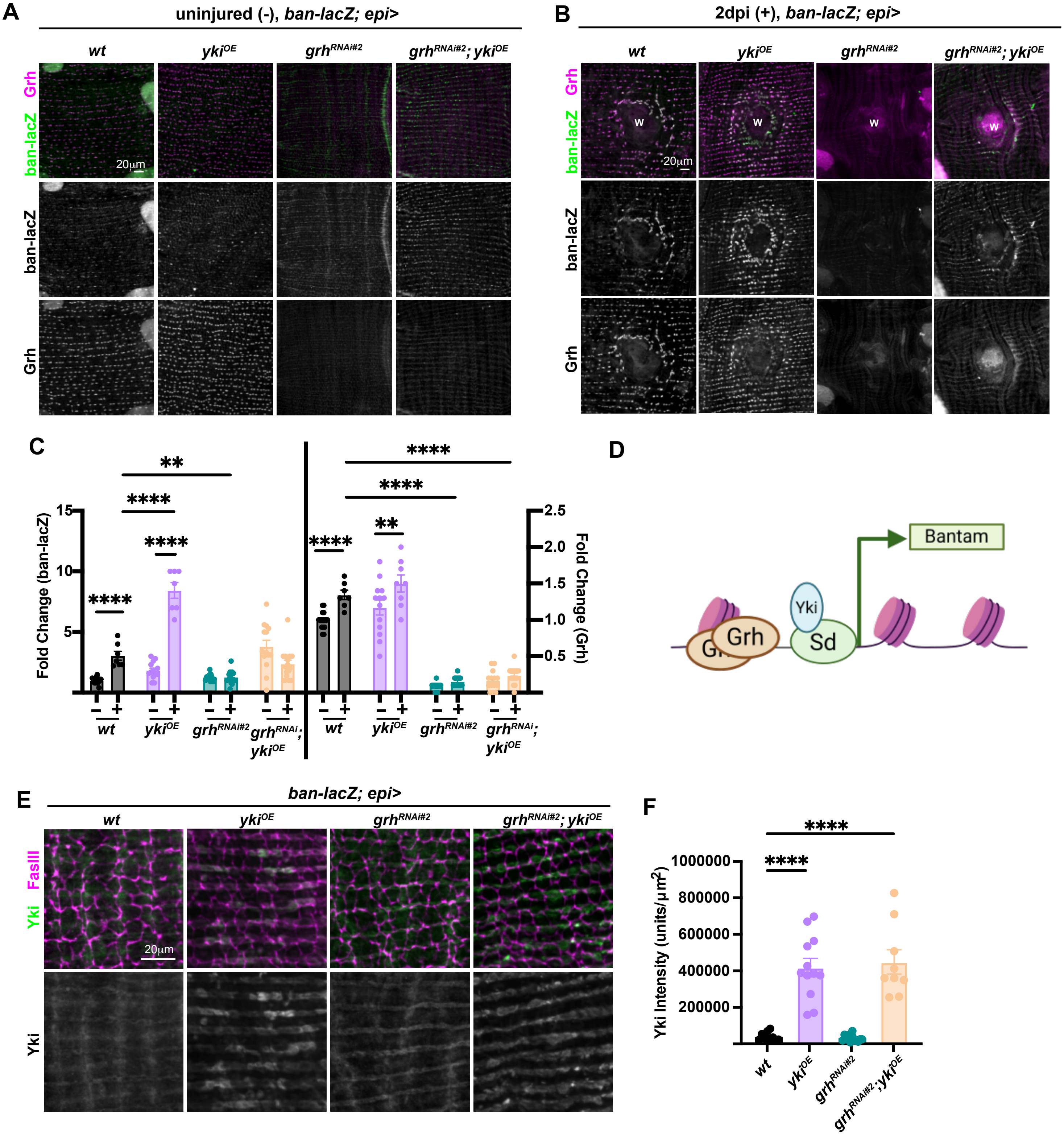


**Figure S4. Grh regulates yki-dependent *bantam* expression post injury.** (A) Representative immunofluorescent images of bantam reporter (*ban-lacZ*) expression in adult epithelium for strains indicated in either uninjured (-) or (B) 2dpi (+). Wound site (W). (C) Quantification of fold change in *ban-lacZ* and Grh expression in the epithelial nuclei from uninjured (-) and 2dpi (+) strains. Data represents the mean +/- standard error with significance determined by Two-way ANOVA with Tukey’s multiple comparisons test and P-values, *P<0.05, ***P<0.001, ****P<0.0001. (D) Illustration of Grh’s regulation of yki-dependent gene expression, including microRNA *bantam*. Created with Biorender.com. (E) Representative immunofluorescent [illegible] the fly epithelium, which is not affected by the knockdown of *grh*. (F) Quantification of yki expression in uninjured fly epithelium. Data represents the mean +/- standard error with significance determined by One-way ANOVA with Dunnett’s multiple comparisons test.

**Supplementary Table 1. *Drosophila* strains used in the study.**

| Strain | Strain (Genotype) | Stock number | Source |
| --- | --- | --- | --- |
| $w^{1118}$ | w[1118] | 5905 | Bloomington Drosophila Stock Center |
| *epi-Gal4* | w[1118]; P{y[+t7.7] w[+mC]=GMR51F10-GAL4}attP2 | 38793 | Bloomington Drosophila Stock Center |
| UAS-uXS-Cas9 | P{ry[+t7.2]=hsFLP}12, y[1] w[*]; P{y[+t7.7] w[+mC]=UAS-uXSCas9}attP40 | v340000 | Vienna Drosophila Stock Center |
| $UAS\text{-}yki^{OE}$ | w[*]; P{w[+mC]=UAS-yki}3/TM3, Sb[1] | b600526 | Bloomington Drosophila Stock Center |
| $UAS\text{-}grh^{RNAi\#2}$ | P{KK109135}VIE-260B | v101428 | Vienna Drosophila Stock Center |
| $UAS\text{-}grh^{RNAi\#3}$ | y1 v1; P{TRiP.JF02305}attP2 | b28820 | Bloomington Drosophila Stock Center |
| $UAS\text{-}grh^{OE}$ | N/A | | Kim and McGinnis, 2011 |
| $grh^{gRNA}$ | P{hsFLP}1, y1 w1118; P{HD_CFD00483}attP40/CyO-GFP | v341418 | Vienna Drosophila Stock Center |
| *ban-lacZ* | N/A | | Brennecke et al. 2003 |
| *UAS-CD8.mRFP* | w[*]; P{w[+mC]=UAS- | b27392 | Bloomington Drosophila |

| | | | |
|---|---|---|---|
| | mCD8.ChRFP}3 | | Stock Center |
| $tub\text{-}Gal80^{AID}$ | w[1118]; PBac{y[+mDint2] w[+mC]=tubP-TIR1-2A-GAL80.AID}VK00040 | b92470 | Bloomington Drosophila Stock Center |
| $UAS\ E2F1^{RNAi}$ | P{KK100304}VIE-260B | v108827 | Vienna Drosophila Stock Center |
| $UAS\text{-}Rac^{DN}$ | y[1] w[*]; P{w[+mC]=UAS-Rac1.N17}1 | b6292 | Bloomington Drosophila Stock Center |

**Supplementary Table 2. Antibodies used in the study.**

| Antibody | Dilution | Catalog number (Antibody Registry) | Source |
|---|---|---|---|
| Rabbit anti-Grh | 1:300 | N/A (AB_2568305) | Kim and McGinnis, 2011; Losick et al., 2016 |
| Mouse anti-FasIII | 1:50 | 7G10 (AB_528238) | DSHB |
| Chicken anti-bgal | 1:100* | AB9361 (AB_307210) | Abcam |
| Rabbit-RFP | 1:1000 | PA1-986 (AB_560939) | Thermofisher |
| Donkey anti-rabbit 488 | 1:1000 | A21206 (AB_2535792) | Thermofisher |
| Goat anti-mouse 568 | 1:1000 | A11031 (AB_144696) | Thermofisher |
| Donkey anti-rabbit 568 | 1:1000 | A10042 (AB_2534017) | Thermofisher |
| Goat anti-mouse 488 | 1:1000 | A11001 (AB_2534069) | Thermofisher |
| Goat anti-mouse 633 | 1:1000 | A21052 (AB_2535719) | Thermofisher |
| Rabbit anti-Yki | 1:50 | N/A | Duojia Pan (UT Southwestern) |

*primary antibody was preabsorbed against WT fly abdomens before use to reduce background staining
